# Council: reconstructing prospective research trajectories from rice-breeding literature with multi-agent reasoning

**DOI:** 10.64898/2026.12.01.770415

**Authors:** Zhibo Meng, Nengfu Xie, Qianjie Lv, Yue Wang, Xiaoli Wang, Jingchao Fan, Zhonghe Zhao, Rui Man, Hao Wu, Xin Wang, Jian Fang, Xiaoxiao Li, Yuxin Li, Hailong Liu

**Affiliations:** Agricultural Information Institute, Chinese Academy of Agricultural Sciences, Beijing 100081, China; National Agricultural Science Data Center, Beijing 100081, China; Institute of Farmland Irrigation, Chinese Academy of Agricultural Sciences, Xinxiang 453002, China

## Abstract

Extensive genetic, physiological and agronomic evidence is available for rice breeding, yet turning published findings into an experimental plan requires researchers to connect alternative explanations with tests and the decisions that follow from their outcomes. Here, we developed Council, a multi-agent framework that reconstructs these relationships as prospective research trajectories. Independent generation branches prepare experimental programmes and mechanistic hypotheses, which are brought together with conditional predictions by a deterministic composer and assessed by scientific and statistical reviewers. CouncilInstruct comprises 6,670 trajectories linked to their source publications. In matched construction comparisons, Council scored above Direct and retrieval-augmented generation by 0.41 and 0.37 points, respectively, on a 0–10 scale, particularly for controls, measurements and statistical specification. Scores for hypothesis discrimination and evidence grounding were lower, indicating that clearer experimental specifications did not consistently translate into more decisive tests. Adapting a compact model with CouncilInstruct also improved question-only research planning. Joint scientific and statistical review increased recall of model-adjudicated planning gaps from 51.4% to 64.3%. In a proposed SRS1/DEP2 study, the trajectories linked established rice phenotypes to alternative mechanistic tests and conditional breeding choices. Exploratory researcher-use evaluations showed higher planning quality and shorter planning time, accompanied by slightly lower biological-plausibility ratings. Council thus provides a source-linked resource for generating, learning and examining research plans in which literature evidence, proposed experiments and subsequent decisions remain connected.

## Introduction

Improving rice yield, grain quality and stress adaptation requires understanding the combined effects of genetic variation, gene regulation and environmental responses [1–6]. Genome sequencing, association mapping and pangenome analyses have uncovered loci and alleles associated with agronomic traits [7–10]. Functional studies have also connected individual genes with drought adaptation, blast resistance and pericarp pigmentation [11–13]. These advances supply both candidate biological explanations and experimental precedents. Applying them to a new question is less straightforward. A researcher must decide which of several explanations is plausible, design observations that can separate them and determine how each possible result should guide further experiments or breeding decisions. Evidence reported across different genetic backgrounds, tissues, developmental stages and environments must therefore be brought into a common research plan. The challenge is not simply retrieving relevant information but organising that information for prospective investigation.

Several resources have improved access to the evidence needed for this task. Oryzabase, RiceVarMap and MBKbase organise information on rice genes, variants and molecular breeding [14–16]. Plant Reactome provides comparative pathway information, whereas the Rice Genome Annotation Project supplies genome annotations [17–18]. The Plant Structure Ontology, MIAPPE and BrAPI address plant anatomical terminology, phenotyping metadata and data exchange among breeding information systems [19–21]. Domain-oriented language resources now offer additional routes to published knowledge. SeedLLM·Rice combines a language model with a rice knowledge graph, and TeroSeek links literature-derived relations to retrievable source passages [22–23]. Retrieval-augmented language models further support evidence-based literature synthesis [24–25]. These resources make existing findings easier to locate and organise. Research planning involves a further step: deciding how plausible biological explanations can be compared experimentally, what outcomes each predicts and which subsequent actions those outcomes would justify.

Scientific instruction datasets and agent-based systems have addressed different aspects of reasoning over research literature. Mol-Instructions and Biology-Instructions provide biomolecular and multi-omics tasks for instruction tuning [26–27], while SciRIFF, SciAssess and SciDQA target instruction following, literature analysis and scientific reading [28–30]. ReAct couples reasoning with tool use [31], while ChemCrow applies tool-assisted language models to chemical problems [32]. More recent scientific agents coordinate hypothesis formulation, critique and laboratory-oriented activities, although the extent of experimental validation differs among systems [33–37]. The opportunities and challenges of agentic research have also been examined more broadly [38]. In plant science, PhenoAssistant supports natural-language coordination of phenotyping analyses [39], and Stress Knowledge Map connects curated biological interactions with hypothesis development and validation design [40]. Together, these studies demonstrate different ways of moving from scientific information towards research activity. For planning derived directly from literature, an unresolved representation problem remains: retaining the question, competing explanations, discriminating tests, anticipated outcomes and subsequent decisions as parts of one learnable research object.

In this study, *prospective scientific reasoning* refers to using existing literature to formulate connected hypotheses, proposed experiments, expected observations and conditional decisions. We call the resulting linked record a *research trajectory*. Its mechanistic component describes how a perturbation may lead to a phenotype and identifies alternative explanations. Its experimental component specifies the materials, treatments, controls, readouts and analyses needed to compare those explanations. For example, molecular association, hormone abundance and cell-proliferation measurements examine different levels of a proposed biological process; their value depends on whether the candidate mechanisms predict different responses. The trajectory also records how each possible finding would affect the next investigation or breeding choice.

We developed Council to reconstruct such trajectories from rice-breeding literature and examine their scientific planning content. Given the same question and source context, the Evidence Cartographer prepares an experimental programme, while the Hypothesis Architect independently proposes primary and competing mechanisms. The Trajectory Composer joins their outputs through deterministic field mapping and retains the proposed tests, expected outcomes, analyses and conditional decisions. The Mechanism Examiner and Statistical Auditor then provide complementary diagnostic assessments. These records form CouncilInstruct, which we use to adapt a compact model for planning from questions alone. We characterise the resource and compare construction strategies, then examine the planning content transferred to model responses and the gaps detected by the reviewers. Finally, an SRS1/DEP2 case and exploratory researcher-use evaluations illustrate the same planning structure in a biological question and in expert assessment.

## Results

### Literature-derived trajectories organise hypotheses, experiments and breeding decisions

We first examined how Council converts a literature-derived scientific question into a research trajectory. Each record starts from the question, background and research objectives retained from its source paper (Fig. 1A). Two independent model calls then address the same biological context. The Evidence Cartographer defines the experimental materials, interventions, controls, measurements and quantitative comparisons. The Hypothesis Architect formulates a conditional primary hypothesis, competing explanations and proposed tests capable of distinguishing them (Fig. 1B). Separating these tasks allows the experimental design and mechanistic alternatives to be developed independently without losing their shared research question.

**Figure 1.**
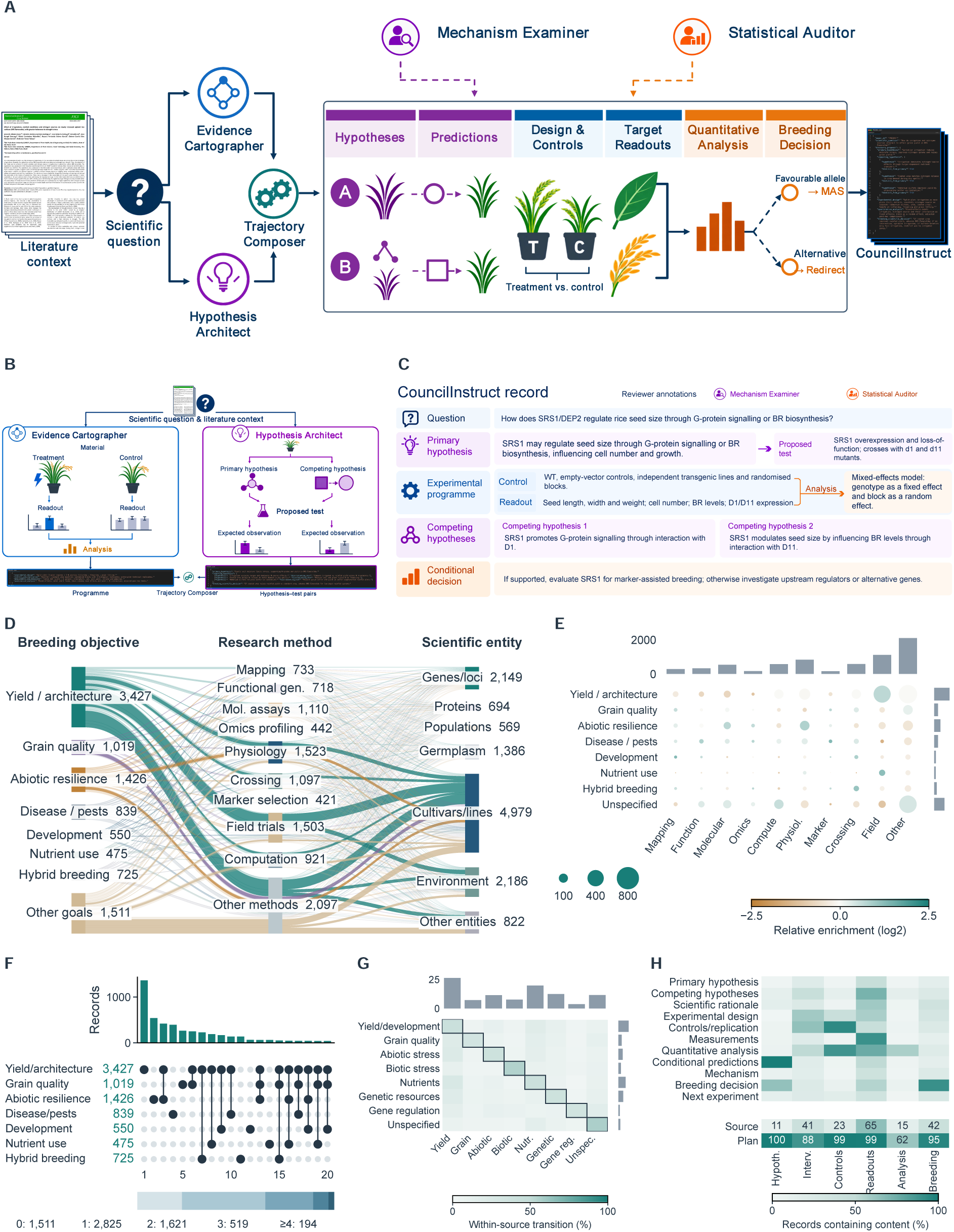
Construction and composition of literature-derived research trajectories. **(A)** A scientific question and the associated rice-breeding literature context enter two independent branches for experimental planning and mechanistic hypothesis generation. The deterministic Trajectory Composer assembles their outputs; annotations from the Mechanism Examiner and Statistical Auditor accompany the CouncilInstruct record. **(B)** Experimental-planning and competing-hypothesis branches, with dark insets showing excerpts of source-linked or generated text. **(C)** Structure of a record containing the question, hypotheses, controls, readouts, analysis and conditional breeding action. Reviewer annotations remain separate from generated content. **(D)** Associations among breeding objectives, research methods and scientific entities in 6,670 records. Each record contributes a total weight of one, divided among its coded category combinations. Ribbon widths show fractional association weights, while node counts give unweighted category occurrences. **(E)** Objective–method co-occurrence: circle area represents fractional co-occurrence, colour gives log2 enrichment over the expectation under independence, and marginal bars show weighted category totals. **(F)** The twenty most frequent exact intersections of named breeding objectives. The lower distribution covers records with zero, one, two, three or at least four named objectives. **(G)** Row-normalised transitions from source title/abstract topics to generated-question topics; diagonal outlines mark topic-family retention. **(H)** Occurrence of six planning-component categories across 11 proposal fields, with the corresponding prevalence in source titles/abstracts and generated proposals below. Panels D–H characterise the organisation of content, not its biological validity.

The Trajectory Composer brings both outputs into a single structured proposal (Fig. 1C). It maps the experimental programme and hypothesis–test pairs into fixed fields and assembles expected outcomes from the conditional primary hypothesis and templates assigned to competing explanations. The Mechanism Examiner checks evidential support, falsifiability and the ability of the proposed tests to distinguish mechanisms; the Statistical Auditor evaluates replication, experimental units and correspondence between the design and statistical analysis. Their assessments are retained as diagnostic annotations alongside the proposal. This procedure yielded 6,670 source-linked records in CouncilInstruct. For model adaptation, the question serves as the input and its corresponding structured trajectory as the target response. Within each record, the explanations, planned comparisons, expected observations and next decisions remain linked rather than appearing as separate text fragments.

We next characterised the range of research problems represented in CouncilInstruct (Fig. 1D). Records concerning yield and architecture frequently involved mapping, field trials and cultivar investigations, whereas those on abiotic resilience also drew on functional genetics and physiological analysis. Accounting for the prevalence of each category revealed enrichment of field and agronomic trials for yield and architecture, physiology and phenotyping for abiotic resilience, and crossing and selection for hybrid breeding (Fig. 1E). Yield and architecture were most frequently combined with abiotic resilience among the named multi-objective intersections (Fig. 1F). Thus, the resource represents molecular perturbations, population-level comparisons and field-scale selection within a common planning format while retaining their distinct breeding objectives.

Generated questions largely retained the topics of their source titles and abstracts, but some redirected the emphasis of the investigation (Fig. 1G). Biotic-stress and defence questions showed the strongest retention within their original topic family. Questions about yield and architecture also extended to nutrient use and agronomic management. The resulting plans made several research operations more explicit: terms describing controls and replication, quantitative analysis and breeding decisions occurred more frequently than in the paired source titles and abstracts and appeared in different proposal fields (Fig. 1H). These comparisons describe what the resource contains and how its contents are organised, at the lexical and structural levels. We assessed the quality of the proposed experiments separately through controlled construction comparisons.

### Role separation improves experimental specification but not every dimension of scientific reasoning

To determine whether role separation improves the generated plans, we evaluated four construction strategies on 300 assigned rice-research questions spanning ten topic domains and two complexity strata (Fig. 2A,B). Council, Direct, retrieval-augmented and single-pass generation were scored with the same rubric; only questions with ratings for both arms entered each paired comparison. Council achieved mean scores of 5.03 versus 4.62 for Direct, 5.03 versus 4.66 for retrieval augmentation and 5.05 versus 3.69 for single-pass construction. The respective paired differences were 0.41, 0.37 and 1.36 points, with 95% bootstrap intervals of 0.31–0.52, 0.27–0.47 and 1.25–1.47 (Fig. 2C,D; Table 1). The strongest separation was from single-pass generation. Relative to Direct and retrieval augmentation, the main improvement involved design rigor, whereas breeding-utility scores were similar (Fig. 2E).

**Figure 2.**
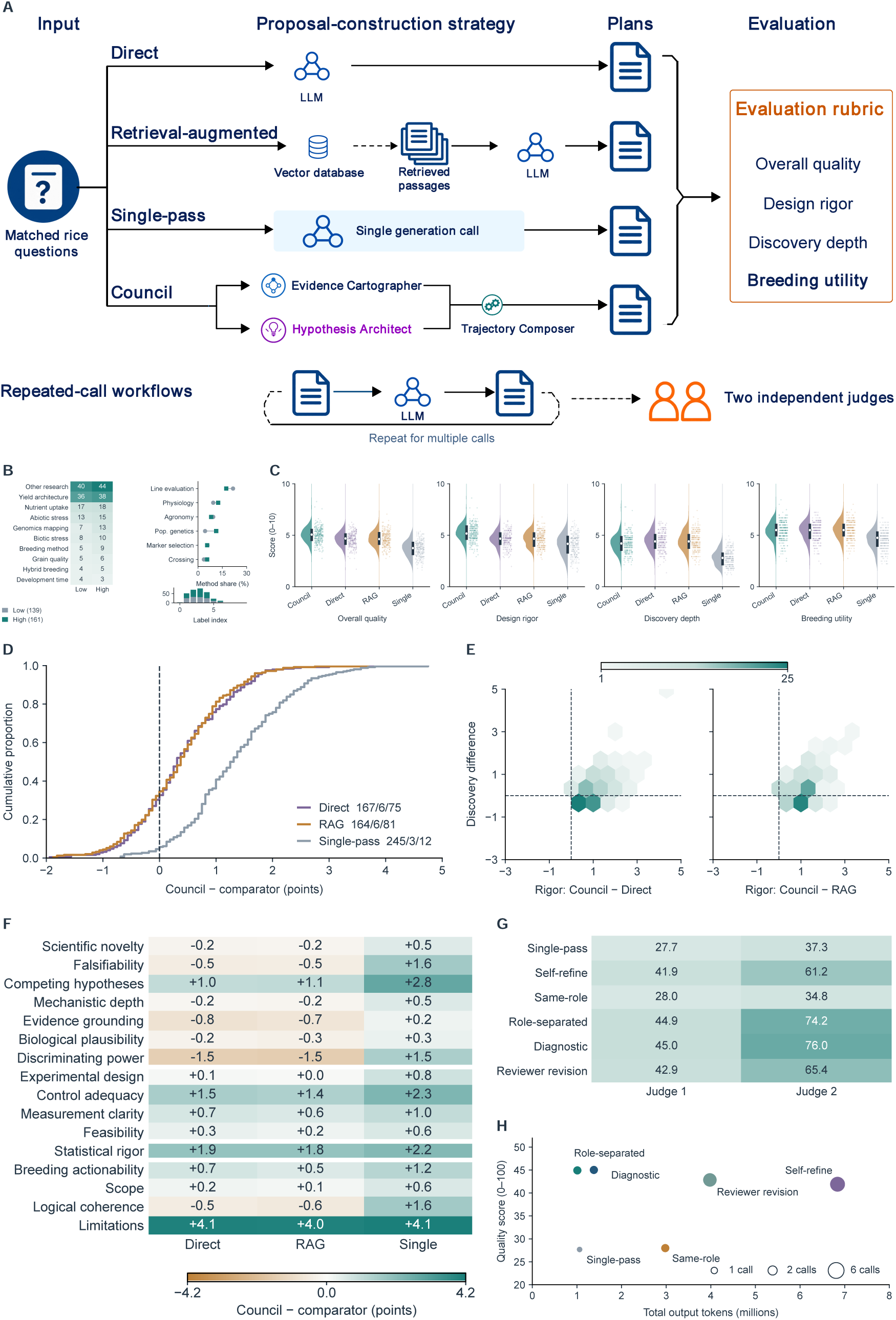
Role separation improves experimental specification, with different effects across reasoning dimensions. **(A)** Four construction strategies—Direct, retrieval-augmented, single-pass and Council—are evaluated on matched rice-research questions; six workflows are also compared in a separate repeated-call analysis. **(B)** The 300 assigned questions by research domain, complexity, number of labels and method class. **(C)** Distributions of overall quality, design rigor, discovery depth and breeding utility on the 0–10 construction rubric. Half-violins represent density, dots individual rated records, white markers medians and dark intervals interquartile ranges. **(D)** Empirical cumulative distributions of the paired overall-score difference (Council minus comparator). The legend reports wins, ties and losses; paired sample sizes are 248, 251 and 260 for Direct, retrieval augmentation and single-pass construction. **(E)** Paired differences in design rigor and discovery depth on common axes. Zero-reference lines show the direction of each contrast; shaded hexagons give binned question counts. **(F)** Council-minus-comparator differences for 16 rubric dimensions. Teal indicates positive and ochre negative differences. The ‘Limitations’ dimension measures explicit treatment of limitations, not their absence. **(G)** Average scores from two judges for six repeated-call workflows. The native 1–8 scale was converted to 0–100 and is distinct from the 0–10 rubric in C–F. **(H)** Judge 1 score against actual generated output tokens; point area represents the mean calls per question. Actual usage is distinguished from the shared six-call ceiling.

**Table 1.** Paired construction comparisons.

| Comparator | Council mean | Comparator mean | Mean difference | Paired questions | 95% interval |
|---|---|---|---|---|---|
| Direct | 5.03 | 4.62 | +0.41 | 248 | 0.31–0.52 |
| RAG | 5.03 | 4.66 | +0.37 | 251 | 0.27–0.47 |
| Single-pass | 5.05 | 3.69 | +1.36 | 260 | 1.25–1.47 |

Individual evaluation dimensions revealed a distinction between specifying a research programme and making its tests decisive (Fig. 2F). Compared with Direct and retrieval-augmented construction, Council received higher ratings for competing-hypothesis structure, adequacy of controls, clarity of measurements and statistical rigor. Its larger positive score on the rubric’s ‘limitations’ dimension means that limitations were described more explicitly; it does not indicate better experimental discrimination. In contrast, falsifiability, discriminating power and evidence grounding received lower ratings. The separate generation branches made mechanistic alternatives and experimental components more explicit, but the deterministic composer did not jointly optimise the contrasts between hypotheses. Consequently, a proposal could be well specified without identifying an observation that distinguishes its competing explanations. These results identify hypothesis–experiment correspondence as a separate challenge for research planning.

We also asked whether simply repeating generation calls could account for the improvement. A six-arm comparison used the same ceiling of six calls and examined single-pass generation, same-role repetition, self-refinement, role-separated construction, diagnostic construction and reviewer-directed revision (Fig. 2G). Both judges ranked the role-separated and diagnostic workflows above single-pass and same-role repetition, with self-refinement and reviewer-directed revision between them. Task allocation therefore contributed to performance beyond the opportunity to call the model repeatedly. To relate this difference to computational use, we plotted planning quality against actual output-token volume and recorded the mean calls per question separately (Fig. 2H). This distinguishes resources consumed by each workflow from the common call ceiling.

### CouncilInstruct transfers experimental-planning structure to question-only generation

We then examined whether CouncilInstruct could train a compact model to produce research plans when given only a question (Fig. 3A). On the Formal-150 benchmark, the Council-adapted model achieved a reported overall planning score of 78.4, compared with 63.5 for Base, 67.2 for Direct and 69.6 for retrieval-augmented training (Fig. 3B). The model ordering was the same for the 100 retrospective and 50 open questions, although every model scored lower on open questions (Fig. 3C). The largest differences among the reported dimensions concerned controls, experimental design, quantitative analysis and breeding relevance (Fig. 3D). The improvement therefore centred on content needed to plan and assess experiments and breeding activities.

**Figure 3.**
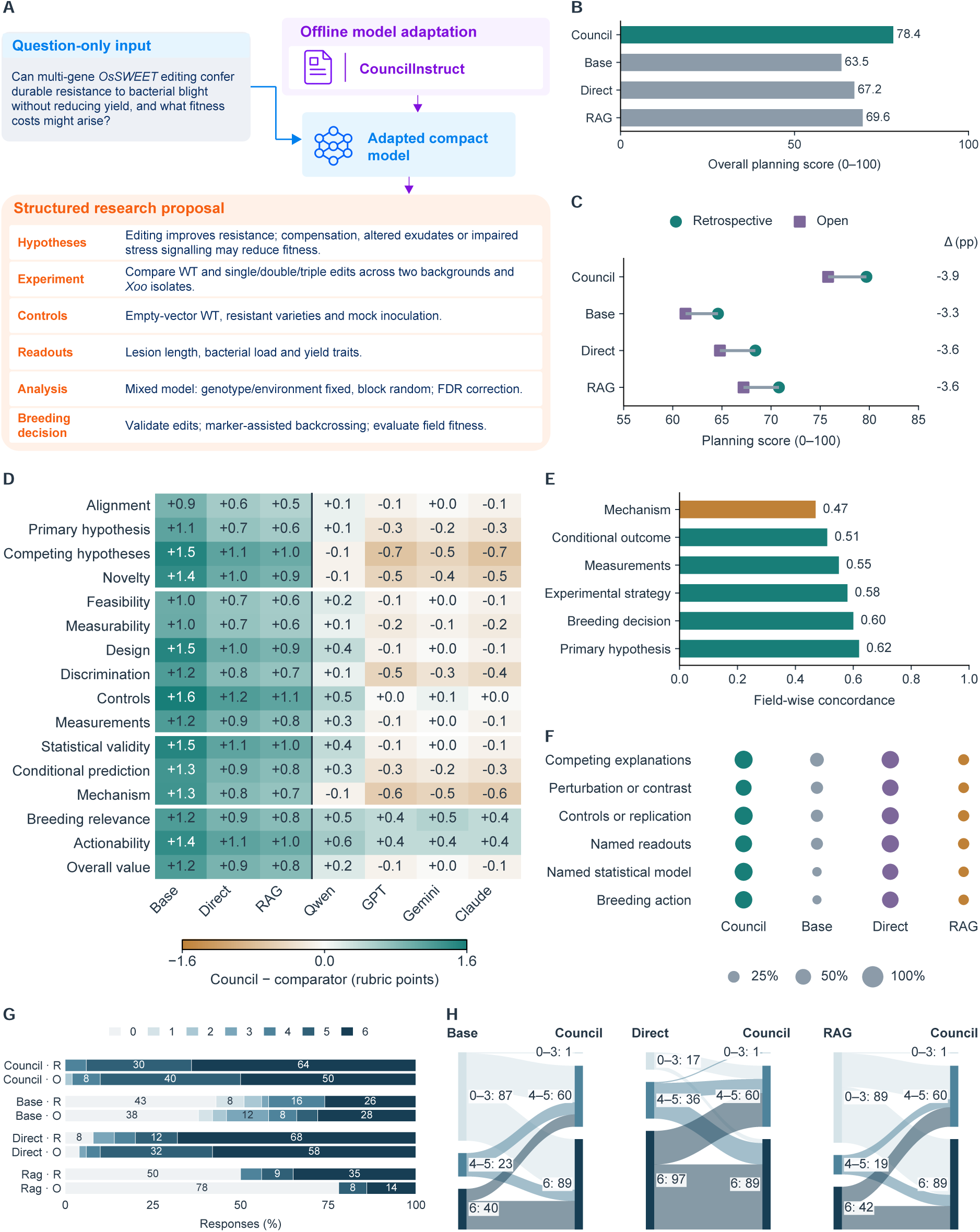
Transfer of research-planning content from CouncilInstruct to question-only responses. **(A)** Offline adaptation with CouncilInstruct and an illustrative generated answer to a rice bacterial-blight editing question. The excerpt represents a proposed plan, not a completed biological experiment. **(B)** Supplied overall mean scores on Formal-150 for Council, Base, Direct and retrieval-augmented models (0–100). **(C)** Mean scores for the 100 retrospective and 50 open questions; values at right are open-minus-retrospective differences in percentage points. **(D)** Council-minus-comparator scores in 16 dimensions of a separate 1–5 rubric, showing three local baselines and larger external models. **(E)** Retrospective agreement with source reports by response field, with the lowest value for mechanistic interpretation. B–E are based on supplied aggregate evaluation summaries. **(F)** Frequency of six explicitly named planning components in the 150 actual responses from each local model; bubble area shows the percentage of responses. **(G)** Distribution of responses with zero to six named components, separated into retrospective (R; n = 100) and open (O; n = 50) questions. **(H)** Same-question shifts in component coverage from each local comparator to Council, grouped as 0–3, 4–5 and all 6 components across 150 questions. Panels F–H use the lexical and field-based criteria described in Methods and retain every response in the denominator. Explicitly mentioning a component does not establish its correctness or validate a mechanism.

To see whether these scores corresponded to explicit scientific content, we analysed 150 generated responses from each of the four local models. Six components were coded: competing explanations, perturbations or contrasts, controls or replication, biological readouts, statistical models and breeding actions. Council responses frequently named these elements, although Direct also covered a broad set of components (Fig. 3F). Their co-occurrence distinguished plans containing all six components from responses with only part of the programme, and revealed differences across models and between retrospective and open questions (Fig. 3G). Same-question comparisons further showed transitions in component coverage from each comparator to Council (Fig. 3H). This response-level analysis identifies the planning content behind the aggregate scores without treating the presence of a component as proof that it is correct.

A separate retrospective assessment compared the generated fields with source reports. Concordance was greatest for the primary hypothesis and breeding decision, and lowest for mechanistic interpretation (Fig. 3E). Component coverage and agreement with reported biology therefore measured different properties of the responses. Taken together, the scoring profiles, field comparisons and response analysis show transfer of experimental and breeding-planning structure to question-only generation. The weaker mechanistic concordance also parallels the construction comparison: producing the elements of a plan is not the same as aligning its biological explanation with the evidence.

### Complementary review identifies connected gaps in experimental inference

Council’s two reviewers examine different aspects of the same proposed experiment. We assessed their recommendations using seven planning-gap categories assigned by a separate blinded model. Complete labels were available for 295 of the 300 sampled proposals, and 140 contained at least one adjudicated gap (Fig. 4A,C). Unsupported mechanistic reasoning and weak breeding actionability were among the most common deficiencies, while the absence of competing explanations was rare. Most flagged problems therefore concerned the support for proposed explanations and their practical implications rather than whether a proposal listed more than one hypothesis.

**Figure 4.**
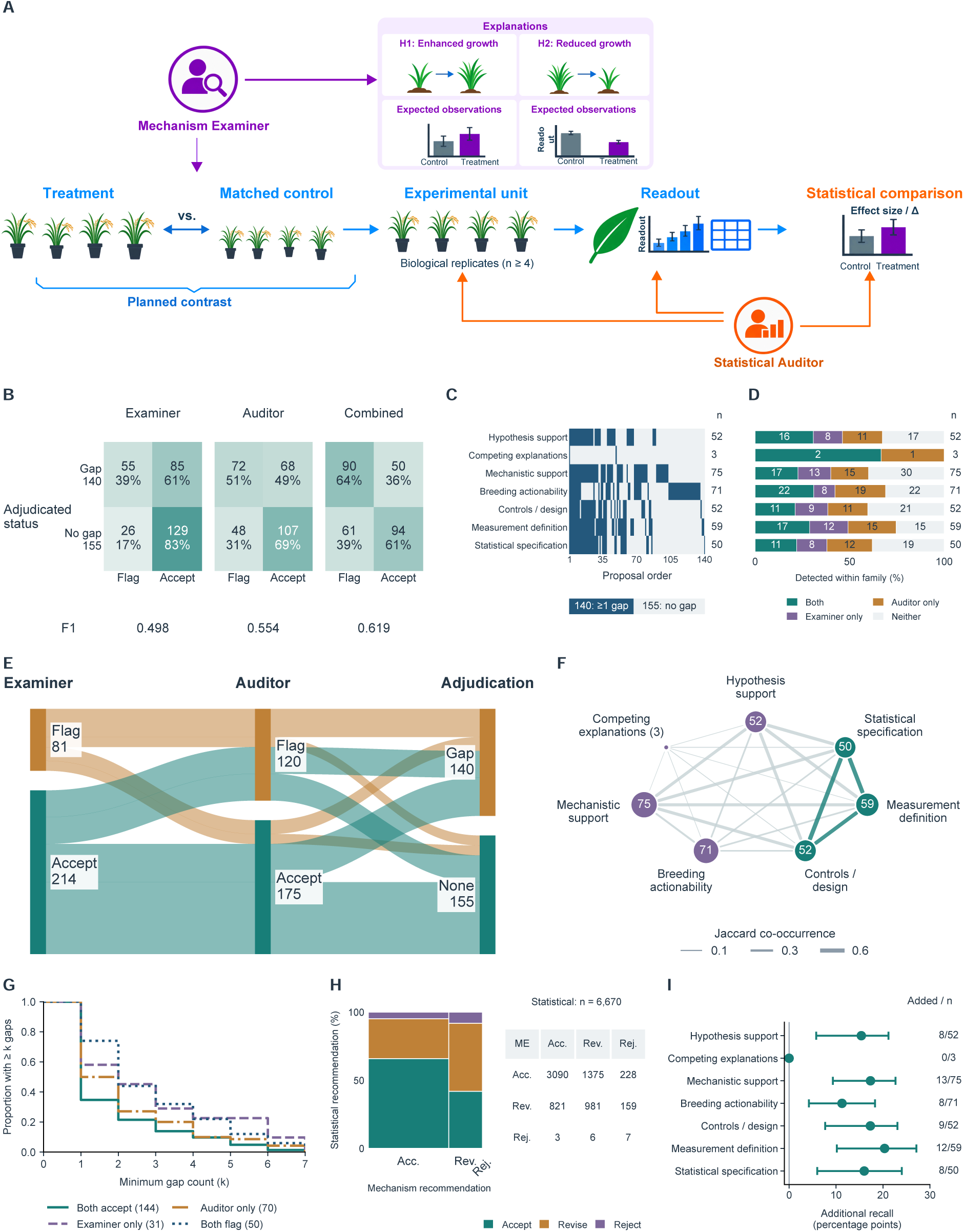
Complementary scientific and statistical review reveals co-occurring gaps in proposed experiments. **(A)** Schematic targets of the two reviewers. The Mechanism Examiner considers competing explanations and expected contrasts; the Statistical Auditor considers controls, experimental units, readouts and statistical comparisons. Treatment groups are illustrative rather than observed experimental data. **(B)** Revise/reject flags compared with gap/no-gap labels assigned by an independent blinded model for 295 fully adjudicated proposals (140 with at least one gap and 155 without). Counts, row percentages and F1 scores are displayed; the combined rule flags a proposal if either reviewer does. **(C)** Seven gap categories in the 140 gap-bearing proposals, ordered by burden, with all 295 proposals represented by gap status in the lower strip. **(D)** Within each category, detections by both reviewers, the Examiner alone, the Auditor alone or neither; counts and proportions use the relevant category denominator. **(E)** Flows among Examiner recommendations, Auditor recommendations and adjudicated gap status in 295 proposals. **(F)** Network of co-occurring gap categories. Node area represents prevalence and edge width their Jaccard overlap. **(G)** Proportion of proposals containing at least k gaps across joint-recommendation groups. **(H)** Paired recommendation matrix for all 6,670 records; no independent gap labels are available for this full set. **(I)** Additional recall from combining reviewers compared with the higher-recall individual reviewer in each category. Plotted estimates include additional detections/total cases and 95% paired-bootstrap intervals. B–G and I concern the 295 model-adjudicated proposals; agreement with model labels is not experimental verification of biological truth.

The two review roles captured overlapping but nonidentical sets of problematic proposals. Defining revision or rejection as a positive flag, their combined recommendations increased recall of model-adjudicated gaps from 51.4% for the better individual reviewer to 64.3%, with similar precision (Fig. 4B). Among gap-bearing proposals, both reviewers flagged 37; the Mechanism Examiner alone flagged 18 and the Statistical Auditor alone flagged 35 (Fig. 4D,E). Additional family-level coverage was greatest for measurement definition, controls and design, and mechanistic support (Fig. 4I). The increase therefore reflected information contributed by each specialist assessment rather than repeated application of an identical review criterion.

The coded deficiencies were themselves related. Problems in controls and experimental design commonly co-occurred with gaps in statistical specification; measurement-definition gaps also overlapped with statistical gaps (Fig. 4F). These components define different parts of one comparison: a control establishes the contrast, a readout specifies its observable response and an analysis model estimates the contrast. Revising one can therefore change what is needed from the others. Multiple adjudicated gaps were more common among proposals that both reviewers recommended for revision or rejection (Fig. 4G). Their recommendations also differed substantially across all 6,670 CouncilInstruct records (Fig. 4H). Such disagreement is useful for locating issues that merit expert revision. Recall here describes agreement with blinded model labels, not experimental confirmation of the proposals’ biological validity.

### An SRS1/DEP2 trajectory links candidate mechanisms to conditional breeding choices

We used a seed-size question involving SRS1/DEP2 to examine how the planning format handles a specific rice-biology problem. SRS1 and DEP2 refer to the same gene. Published work links loss of SRS1/DEP2 to changes in grain shape, lemma-cell number and cell length, and associates DEP2-related panicle elongation with cell proliferation [41–42]. Starting from these observations, Council proposed two candidate routes involving D1-associated G-protein signalling and D11-related brassinosteroid regulation (Fig. 5A). D1 encodes a G-protein subunit; D11/CYP724B1 functions in brassinosteroid biosynthesis, and d11 mutants have shorter seeds [43–44]. These known functions motivated the proposed tests. They do not establish direct regulation between SRS1 and D1 or D11.

**Figure 5.**
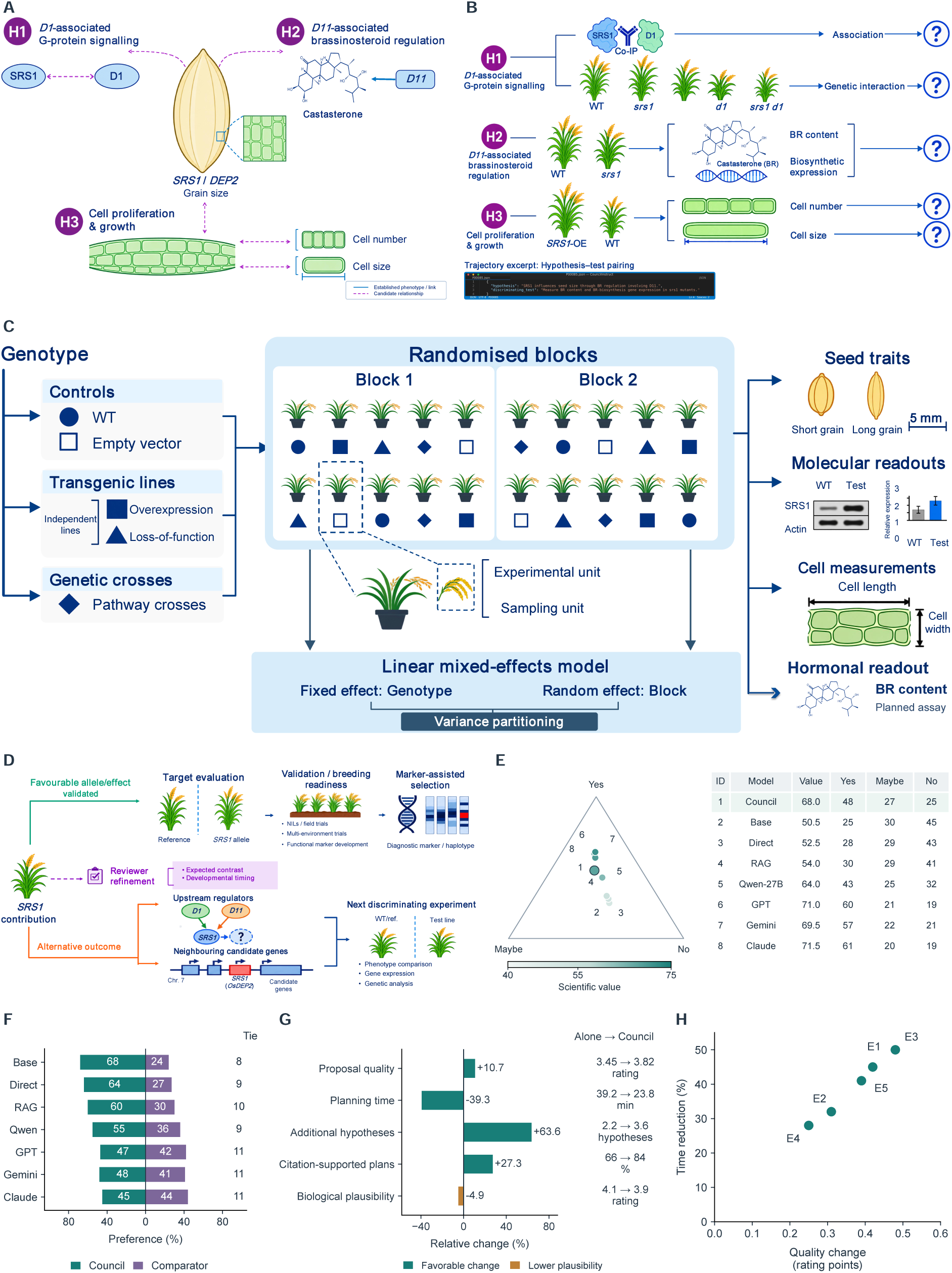
Proposed tests and conditional breeding decisions in an SRS1/DEP2 research trajectory. **(A)** Published seed and lemma-cell phenotypes of SRS1/DEP2 provide the context for three candidate explanation–test routes: D1-associated G-protein signalling, D11-associated brassinosteroid biology, and cell proliferation or enlargement. Dashed connections indicate proposed relationships, not demonstrated SRS1–D1 or SRS1–D11 regulation. **(B)** Planned comparisons include co-immunoprecipitation, wild-type and single- and double-mutant materials, brassinosteroid abundance or expression of biosynthetic genes, and measurements of cell number and size. The dark inset reproduces a generated hypothesis–test excerpt. **(C)** Schematic arrangement of controls, independent transgenic lines, genetic crosses, randomised blocks, sampling units and a proposed mixed-effects analysis. Seed images, immunoblot bands, expression bars and cell/hormone readouts shown in B–C are illustrations of assays or expected output types, not newly measured results or evidence supporting the proposed pathways. **(D)** Outcome-dependent actions. A validated favourable effect would lead to further target evaluation, multi-environment tests and marker development; alternative findings would direct investigation to other regulators or genes. **(E)** Yes/Maybe/No resource-allocation decisions for 100 questions evaluated across eight models, shown in ternary coordinates. The neighbouring table provides scientific-value means and response counts. **(F)** Paired preferences for Council and individual comparators, expressed as percentages with ties reported separately. **(G)** Descriptive changes in proposal quality, planning time, additional hypotheses, citation-supported plans and biological plausibility for expert-only and Council-assisted planning; original values and units are shown at right. **(H)** Changes in quality score and planning time for each of five experts. E–F describe model comparisons on 100 questions; G–H describe five experts completing 20 shared tasks, 10 per condition per expert. A–D do not depict prospective wet-lab validation.

The candidate explanations led to proposed comparisons at several biological levels (Fig. 5B). For the D1-related route, co-immunoprecipitation would assess protein association, and comparisons of single and double mutants would test genetic interaction. For the D11-related route, measurements of brassinosteroid abundance and biosynthetic-gene expression would examine hormonal regulation. Cell-number and cell-size measurements after SRS1 perturbation would connect the candidate molecular processes to growth of the seed tissue. Grain shape alone offers limited separation of these possibilities. The planned readouts address different parts of the proposed mechanisms and indicate where additional comparisons would be required to distinguish direct regulation from downstream growth effects.

The proposed programme also set out the materials and analytical comparisons needed to carry out the tests (Fig. 5C). These included overexpression and loss-of-function lines, crosses with pathway mutants, wild-type and empty-vector controls, independent transgenic lines and randomised blocks. A proposed mixed-effects model would incorporate genotype comparisons and block variation in analyses of seed and molecular measurements. Research and breeding actions were conditional on the resulting evidence. A favourable SRS1 effect would lead to further target evaluation and subsequent marker-assisted selection work; other outcomes would shift attention to upstream regulators or neighbouring candidate genes. Reviewer annotations called for more explicit expected contrasts and better specification of developmental sampling times (Fig. 5D). The trajectory thus sets out the proposed tests and the decision that each outcome could inform.

Finally, we examined the resource in exploratory evaluations involving researchers. Council obtained higher scientific-value scores and more favourable resource-allocation judgements than the local comparators, while preferences against larger external models were more evenly distributed (Fig. 5E,F). In the collaboration summaries, mean proposal quality increased from 3.45 to 3.82 and mean planning time decreased from 39.2 to 23.8 min with Council assistance (Fig. 5G). Experts also produced more additional hypotheses and citation-supported plans. Mean biological-plausibility scores, by contrast, declined from 4.1 to 3.9. All five experts reported improvements in proposal-quality ratings and reductions in planning time (Fig. 5H). These descriptive findings show faster and more extensive planning with Council assistance while retaining a separate need for expert evaluation of biological plausibility.

## Discussion

The central output of Council is a research-planning representation that keeps literature evidence, competing hypotheses, proposed experiments, anticipated observations and conditional choices in the same record. It differs from a conventional collection of facts or question–answer pairs because the links between these elements explain why an experiment is proposed and how its results could change the next step. CouncilInstruct retains those links across 6,670 source-associated trajectories. The model-adaptation and response analyses show that their experimental and breeding-planning content can be reproduced when only a scientific question is supplied. Taken together, these results support a planning representation that can be learned and examined. Whether such plans lead to new biological discoveries remains a question for prospective experimental validation.

An important finding is that more complete experimental plans do not necessarily contain more discriminating experiments. Separating the generation tasks improved the description of alternative hypotheses, controls, measurements and statistical analyses, yet scores for falsifiability, evidence grounding and discrimination remained below those of Direct and retrieval-augmented construction. Mechanistic interpretation also showed the lowest retrospective concordance after model adaptation. The two evaluations point to a common issue: listing plausible mechanisms and appropriate assays is different from predicting observations that distinguish one mechanism from another. For research planning, the crucial question is not only which measurements are possible, but what competing mechanisms would predict under the same comparison. A future objective for trajectory construction could make these contrasting predictions explicit and evaluate a proposed test by its ability to separate them.

The repeated-call experiments further clarify what role separation contributes. Both judges ranked role-separated workflows above single-pass generation and same-role repetition, indicating that the arrangement of tasks matters beyond the number of model calls. The two branches nevertheless invoke the same underlying model independently, and their deterministic assembly does not jointly refine the biological contrasts. The observed benefit is therefore attributable to the organisation and representation of planning tasks rather than demonstrated independent experimental expertise. Other systems serve related but different purposes: retrieval approaches organise cited evidence [24–25], scientific instruction resources support training and evaluation on literature tasks [26–30,45], and scientific agents combine hypotheses, tools and, in some settings, laboratory activities [31–37]. Controlled work on collaboration also shows that additional agents do not always lead to better performance [46]. Council’s contribution within this landscape is a linked trajectory used consistently in construction, model adaptation, diagnostic review and expert assessment.

The review results indicate that errors in scientific planning are often connected across experimental components. A control identifies the contrast of interest, a measurement defines the observable response and the analysis determines how that contrast will be estimated. Changing the endpoint may therefore require a different control, analysis unit or statistical model. The observed co-occurrence of these deficiencies provides a reason to examine the full comparison rather than revising individual fields in isolation. Combining scientific and statistical recommendations identified more proposals carrying gaps under the blinded model assessment, with each reviewer flagging cases missed by the other. These annotations can guide researcher-directed changes to the experiment. They diagnose the proposal; they do not automatically correct it or demonstrate biological validity.

The SRS1/DEP2 case shows how the same structure distinguishes established evidence from a mechanism proposed for testing. Published seed and cellular phenotypes define the starting observations, and known functions of D1 and D11 suggest candidate biological routes [41–44]. Council then associates those routes with tests of molecular interaction, genetic interaction, hormone status and cell growth. Different results would lead to different next steps in the evaluation of SRS1. The case reports neither a newly confirmed SRS1–D1 or SRS1–D11 regulatory relationship nor a measured breeding benefit. Rather, it illustrates how published observations can be used to organise tests and conditional decisions without treating a proposed explanation as an established result.

The adaptation and expert-use findings suggest a role for these trajectories in research conducted with human oversight. After adaptation, models produced more explicit experimental and breeding-planning content from questions alone. In the exploratory expert summaries, assisted planning was faster and produced higher-rated proposals, more additional hypotheses and more citation-supported plans, although mean biological-plausibility ratings were slightly lower. Preferences relative to the larger external models were more balanced than those relative to local comparators. A generated plan can thus enlarge the set of options available for consideration while leaving the plausibility of a mechanism and the priority of an experiment to the researcher. Human–AI literature-mining and analysis systems have shown benefits in other research tasks [47–48]. Here, the expert outcomes are descriptive and the gap labels come from model adjudication; they characterise the planning workflow rather than establish new biological findings prospectively.

Council also occupies a different position from established resources for crop information and prediction. FAIR principles emphasise provenance, metadata and reusable relationships among research objects [49]. Rice databases, pathway resources and genome annotations organise existing biological knowledge [14–18], while ontologies, MIAPPE and BrAPI enable consistent description and exchange [19–21]. Knowledge-oriented language systems and plant stress networks make findings accessible for retrieval, interpretation and hypothesis exploration [22–23,40]. Cropformer and GPS address crop-trait prediction using genotype and auxiliary phenotype information [50–51]. Council instead connects literature evidence to candidate explanations, planned experimental comparisons and decisions that depend on the observed results. The next evaluation should ask whether this form of planning helps researchers select more informative experiments, reprioritise breeding targets and obtain useful biological evidence with less planning effort. CouncilInstruct and its construction, adaptation and diagnostic analyses provide a source-linked resource for examining these questions.

## Methods

### Literature-derived questions and information available for planning

We assembled 6,670 records linked to the publications from which their questions were derived. Scientific questions were based on retained background and research-objective passages. To reduce direct leakage of reported outcomes, the source Results and Discussion were excluded from the generation context [52]. For record *i*, we denote the question as *q_i_*, the retained context as *x_i_* and the source identifier as *π_i_*. These fields connect the publication, derived question and generated trajectory.

### Independent construction of experimental programmes and hypotheses

The Evidence Cartographer and Hypothesis Architect were run in separate calls to the same generation model, each receiving the scientific question and its literature context. With source identifiers and up to 5,500 characters of context, the Evidence Cartographer generated a biological rationale, materials and interventions, controls and replication, measurements, quantitative analysis, a breeding decision and the next experiment. The Hypothesis Architect received up to 3,000 context characters and returned a conditional primary hypothesis, two or three competing explanations with proposed discriminating tests, and a mechanistic interpretation. Output limits were 2,500 and 800 tokens, respectively; temperature was set to zero.

### Trajectory assembly and reviewer assessment

We denote the experimental programme by *p_i_* = *E*(*q_i_, x_i_, π_i_*) and the separately generated hypotheses by *h_i_* = *H*(*q_i_, x_i_*). The deterministic Trajectory Composer constructs *t_i_* = *C{p_i_, h_i_, G*(*h_i_*)*}* by mapping these outputs into a common record. The prediction builder *G* extracts the primary expected outcome from the conditional hypothesis and attaches alternative-outcome templates to the referenced competing hypotheses. Proposed discriminating tests from *h_i_* are preserved. Each record includes the primary and competing hypotheses, rationale, design, controls, measurements, analyses, predictions, interpretation, conditional breeding decision and next experiment.

The assembled proposal was supplied independently to the Mechanism Examiner and Statistical Auditor. The former considered evidential support, falsifiability, differences among explanations and whether the proposed observations could distinguish them. The latter evaluated experimental units, biological replication, randomisation, blocking, endpoints, target contrasts, agreement between analysis model and design, power or precision, and multiplicity. Each reviewer made two assessments. A proposal was recommended for acceptance if either assessment accepted it, for rejection if both rejected it, and for revision otherwise. We retained the review text and annotations with the proposal. For instruction tuning, the scientific question was paired with the rendered proposal as input and target response.

### Source-content structure and planning-component analysis

We classified breeding objectives, research methods and scientific entities in source publications with a phrase taxonomy that accounted for article sections. Objective matching used titles, front matter, abstracts and conclusions; method and entity matching used front matter, abstracts and Methods. We allowed multiple labels and retained the matching passages. Each source record had a total weight of one, distributed equally among its objective–method–entity combinations. To calculate objective–method enrichment, we compared the observed fractional pair weights with values expected under independence from the weighted marginal prevalences. Exact intersections among named objectives excluded the residual Other/unspecified class; unmatched and less frequent combinations were still included in the full coverage totals.

We examined source-to-question topic transitions by coding source titles and abstracts and generated questions independently with the same vocabulary of 35 phrases, grouped into eight topic families. For multi-label records, unit weight was divided equally across the cross-product of source and question families. After row normalisation, the resulting frequencies described question families conditional on each source family. We also coded six planning-component phrase families in the source titles and abstracts and in the 11 proposal fields: competing explanations, interventions, controls and replication, measurements, quantitative analyses and breeding decisions. Component prevalence and distributions across fields were then calculated. These analyses measure lexical organisation, not independently established scientific correctness. The phrase lists and their matching passages accompany the analysis.

### Controlled construction comparisons

We assigned 300 paper/question units across ten topic domains and two complexity strata to four construction conditions: Council, Direct, retrieval-augmented and single-pass generation. The retrieval-augmented condition used Qwen3-Embedding-0.6B for retrieval and reranking [25,53]. After excluding the target paper from the pool, it reranked 50 candidates and returned eight passages of 512 tokens. One common judge assessed 16 dimensions on a 0–10 rubric, and overall quality was defined as the mean of the 16 scores. Design rigor combined design validity, statistical rigor, controls, measurements, feasibility and evidence grounding; discovery depth combined novelty, falsifiability, competing-hypothesis rigor, mechanistic depth and discrimination; breeding utility combined actionability, plausibility, scope and coherence.

Each paired comparison retained questions with valid scores for both relevant construction arms: 248 for Council versus Direct, 251 versus retrieval augmentation and 260 versus single-pass. We calculated confidence intervals from 10,000 question-level bootstrap resamples while preserving the pairing. Two-sided sign tests excluded ties from the denominator, and Benjamini–Hochberg correction was applied separately to the 12 composite comparisons and 48 individual-dimension comparisons. Arm profiles used every available score and excluded missing ratings. Benchmark-composition analyses included all 300 assigned questions.

Under a maximum of six calls, we compared single-pass generation, self-refinement, same-role repetition, role-separated construction, diagnostic construction and reviewer-directed revision. Two judges assessed the outputs on a 1–8 rubric; scores were converted to 0–100 using 100(*s−*1)*/*7. For each workflow, all 300 assigned questions contributed to the reported score, with zero assigned where no usable judgement was obtained. The two judges’ scores were analysed separately. We recorded total output tokens and the mean number of calls actually made per question, distinct from the common ceiling.

### Diagnostic analysis of paired reviewer recommendations

A separate blinded assessment by DeepSeek-v4-pro assigned seven binary gap labels to 300 stratified proposals: weak hypothesis support, absent competing explanations, unsupported mechanisms, weak breeding actionability, inadequate controls or design, ambiguous measurements and inadequate statistical specification. We retained 295 proposals with complete labels; 140 had one or more gaps. Reviewer recommendations to revise or reject were coded as positive flags, and the joint rule flagged a proposal when either reviewer did so. We calculated proposal-level precision, recall and F1. Analyses by gap family partitioned the same proposal-level recommendations rather than using separately trained classifiers for each family.

Proportions were assigned 95% Wilson intervals. For F1 and incremental recall, we used 10,000 paired-proposal bootstrap resamples. Within each gap family, incremental recall equalled joint-review recall minus the higher individual-reviewer recall. Jaccard overlap between two gaps was calculated as the number of proposals containing both divided by the number containing either. We measured gap burden as the sum of binary gap labels per proposal and plotted the proportion with at least *k* gaps. A separate matrix tabulated the two reviewers’ recommendations for the full set of 6,670 records.

### Compact-model adaptation and Formal-150 evaluation

We adapted Qwen3.5-9B-Base with 4-bit NF4 QLoRA [54–55]. The configuration comprised rank 16, alpha 32, dropout 0.05, learning rate 2 *×* 10*^−^*^4^, cosine decay, warm-up ratio 0.03, three epochs, batch size 2, gradient accumulation 8, maximum sequence length 2,048 and bfloat16 computation. Formal-150 contained 100 retrospective questions associated with source papers and 50 open questions. Only the question was supplied at inference, with outcomes reported by retrospective source studies reserved for evaluation. Overall scores, stratum-level and dimension-level results and retrospective concordance were retained from the supplied aggregate summaries.

We separately coded the actual generated text from Council, Base, Direct and retrieval-augmented training, using all 150 responses from each local model. Structured fields were parsed individually; a component counted only when the relevant field explicitly named it. Six predefined bilingual lexical criteria covered competing explanations, perturbations or contrasts, controls or replication, named biological readouts, named statistical models and breeding actions. The denominator included every output, including partial and question-only responses. For each model and question stratum, we calculated prevalence, co-occurrence and the total number of explicitly named components. The response-level data and complete lexical criteria accompany the analysis.

### Case analysis and exploratory expert-use summaries

For the SRS1/DEP2 example, we connected each proposed explanation to its discriminating test and the materials, controls, measurements and analyses specified for that test. Previously published seed and cell phenotypes of SRS1/DEP2 and established D1 and D11 functions supplied the biological context [41–44]. We retained SRS1/DEP2–D1 and SRS1/DEP2–D11 as candidate relationships, not established regulatory interactions. Proposed comparisons were grouped by molecular, genetic, hormonal and cellular readouts. Conditional breeding choices and reviewer comments on expected contrasts and developmental timing were preserved. The illustrations show proposed mechanisms and designs, not newly measured experimental results.

Exploratory expert evaluation used the supplied aggregate results for 100 questions across eight models, including scientific-value scores, Yes/Maybe/No resource-allocation judgements and Council/comparator/tie preferences. Collaboration summaries covered five experts and 20 shared tasks, with ten tasks completed under each condition per expert. We retained the original units for proposal quality, planning time, additional hypotheses, citation-supported plans and biological plausibility, as well as expert-specific differences in quality and time. Results were plotted and interpreted descriptively from the supplied summaries.

### Resource structure

Each CouncilInstruct record contains a source identifier, scientific question, proposal fields and reviewer annotations. We checked required fields and conditional syntax for structural completeness, paper–question correspondence for source linkage, and the distinction between proposed experiments and results reported by the source literature for content consistency.

## Declarations

### Data availability

CouncilInstruct, Formal-150 and the source data underlying the main figures are available at https://hub.basicagridata.cn.

### Code availability

Implementation code, prompts, filter patterns and QLoRA training scripts are available at https://github.com/Meng0329/Council under the zlib licence.

### Author contributions

Conceptualization: Z.M., N.X. and Q.L. conceived the core technical approach and designed the study; Y.W., Z.Z. and H.W. contributed to the overall research direction and scientific guidance. Methodology and software: Z.M., N.X. and Q.L. developed and implemented the multi-agent framework, instruction-construction methodology, model-training pipeline and evaluation framework, with methodological input from Y.W., Z.Z. and H.W. Data curation, investigation and analysis: Z.M., N.X. and Q.L. led the data processing, experiments and formal analyses. Xiaoli Wang, J. Fan, R.M., Xin Wang, J. Fang, X.L., Y.L. and H.L. contributed to data curation, domain evaluation and validation. Supervision: Y.W., Z.Z. and H.W. supervised the research. Writing: Z.M., N.X. and Q.L. wrote the original manuscript; Y.W., Z.Z. and H.W. critically revised the manuscript, and all authors reviewed and approved the final manuscript.

